# Episodic diversifying selection and multinucleotide substitution in the nematode antiviral helicase DRH-1

**DOI:** 10.64898/2026.12.13.773646

**Authors:** Nabanita Ghosh, Anumita Das, Arnab Ghosh, Sanghamitra Basu, Soumi Das, Koushani Ghosh, Anurupa Roy, Soham Ghosh, Anwesha Golder, Debjani Sarkar

**Affiliations:** Department of Zoology, Maulana Azad College, Kolkata, India; Department of Microbiology, Maulana Azad College, Kolkata, India

**Keywords:** DRH-1, *Caenorhabditis*, antiviral RNA interference, episodic diversifying selection, multinucleotide substitution, model adequacy

## Abstract

RIG-I-like helicases sense viral RNA in animals. In *C. elegans* the RIG-I homologue DRH-1 is required for antiviral RNA interference, but its evolutionary history is unexamined. We assembled one-to-one DRH-1 orthologues from 11 *Caenorhabditis* species and tested for episodic diversifying selection under eight formulations spanning three alignment algorithms, trimming and taxon removal. The result was strong and reproducible: gene-wide selection in every formulation (*p* = 0.002–0.016), localised by two independent branch-test implementations to the lineage ancestral to *C. panamensis* and *C. waitukubuli* (aBSREL, Holm-corrected *p* = 1.9 *×* 10^*−*5^; codeml branch-site, *p* = 3.0 *×* 10^*−*13^), with intensified selection on that lineage (RELAX, *K* = 9.3, *p* = 2.2 *×* 10^*−*9^). A recombination screen did not account for it. The signal is nonetheless carried by codons that differ at more than one nucleotide: a model permitting multinucleotide substitution, favoured by 76 AICc units, returns no significant result from any test, whereas synonymous rate variation alone does not. At this panel’s synonymous divergence (median *d* _S_ = 2.28), adaptive multinucleotide change and neutral multiple hits are not separately identifiable. Ancestral reconstruction independently resolves one high-confidence substitution, H370L, on an exposed helicase surface remote from the RNA and from every described interface of the antiviral complex.

## Introduction

Viruses and their hosts are locked in a cycle of adaptation and counter-adaptation. Host genes at the front line of this conflict therefore often carry the signature of recurrent positive selection: an excess of amino-acid-changing substitutions concentrated in particular lineages or protein regions^1^. Antiviral RNA interference (RNAi) genes of *Drosophila* are among the fastest-evolving genes in the genome^2^, and the RIG-I-like receptors that detect viral RNA in vertebrates^3^ show comparable signals across mammals^4^. Whether the related sensors of invertebrates evolve in the same way is much less clear.

In the nematode *C. elegans*, the Dicer-related helicase DRH-1 is the closest homologue of mammalian RIG-I. It is required for efficient antiviral RNAi against Orsay virus, a natural pathogen of intestinal cells^5–9^, and for activation of the intracellular pathogen response, a transcriptional defence programme that follows infection^10^. Natural variation at the locus matters: a deletion polymorphism that disrupts *drh-1* in some wild isolates abolishes viral RNA processing and antiviral immunity^8^. DRH-1 is also well characterised structurally. A 2.9-Å cryo-electron microscopy structure shows its two RecA-like helicase domains and its C-terminal domain engaging double-stranded RNA (dsRNA), and biochemical work places DRH-1 with Dicer (DCR-1) and the dsRNA-binding protein RDE-4 in a complex that cleaves dsRNA^11^. A gene with this profile — an immune sensor, polymorphic in the wild, structurally resolved — is a natural candidate for a history of diversifying selection.

Testing that is easy to propose and hard to do reliably. Tests for episodic positive selection compare non-synonymous and synonymous substitution rates along a phylogeny, and they can be misled by problems that arise before any test is run: mis-annotated or merged gene models, hidden paralogues, and alignment errors that manufacture spurious non-synonymous differences^12,13^. Synonymous sites saturate over deep divergences, which lowers power and makes rate estimates imprecise^14^, and unmodelled variation in synonymous rates among sites inflates false-positive rates^15^. One further assumption is rarely examined. Nearly all codon models forbid a codon from changing at more than one nucleotide at once, yet replication errors frequently alter adjacent sites^16^. When a single mutational event is forced to be explained as several independent non-synonymous substitutions, the inferred rate ratio is inflated, and genome-scale reanalyses show this can account for a large share of reported episodic selection^16,17^.

*Caenorhabditis* species are old and divergent, so all of these issues apply at once. We therefore built this study around deliberate perturbation of both the data and the model rather than around a single preferred analysis. We report a strong and consistent signal of lineage-specific diversifying selection in DRH-1, show that it withstands every perturbation of the data we applied, and then identify the one modelling assumption on which it depends. The outcome is not that the gene escaped selection, but that comparative data at this divergence cannot settle the question — and the reason why is specific, diagnosable and general.

## Results

### A curated panel of 11 one-to-one DRH-1 orthologues

The reference phylogeny recovers an Elegans supergroup of 22 species: the Japonica group (8) and the Elegans group (14)^18^. Sixteen have an annotated genome in WormBase ParaSite release 19^19^ and were audited (Fig. 1b); *C. afra, C. doughertyi, C. kamaaina, C. macrosperma, C. nouraguensis* and *C. wallacei* are in the phylogeny but have no genome there. Candidate DRH-family genes were collected through the database’s orthology and paralogy links to *C. elegans* DRH-1 and its paralogue DRH-3, then adjudicated using a protein phylogeny rooted on the DRH-3 clade, domain profiles and translation checks (Methods). A species entered the panel only if it contributed exactly one full-length, translation-consistent DRH-1 orthologue.

**Figure 1.**
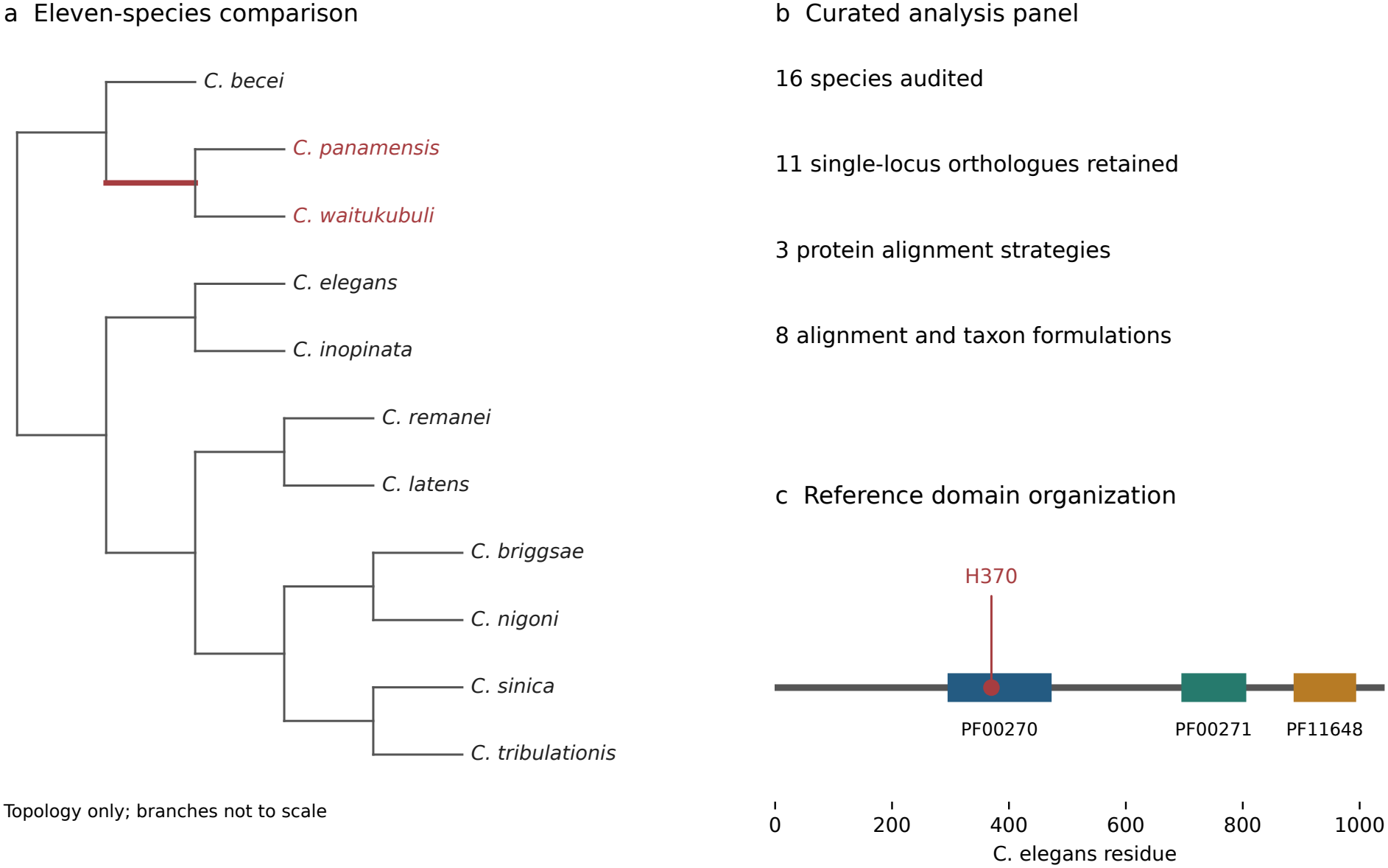
The comparative panel and the position of residue 370. **(a.)** The 11-species topology used in every analysis, pruned from a published phylogenomic tree. The focal lineage, the ancestor of *C. panamensis* and *C. waitukubuli*, is drawn in red. The figure is a cladogram; branch lengths were re-estimated from each codon alignment but are not drawn to scale here. (**b**) The curation and sensitivity framework, from the species audited to the formulations tested. (**c**) Domain architecture of *C. elegans* DRH-1 with the three diagnostic Pfam domains and the position of H370 in helicase domain 1.

Twelve species passed orthology adjudication and four did not: two closely related full-length loci in *C. brenneri*, incomplete or fragmented models in *C. tropicalis* and *C. sulstoni*, and an apparently merged two-gene annotation in *C. zanzibari*. A fifth species, *C. japonica*, was removed at sequence quality control because no authoritative full-length model exists for it (Methods).

The final panel comprises 11 orthologues of 1,017–1,183 residues. Every coding sequence translates exactly into its annotated protein, none contains an internal stop codon, and all share the same domain order: helicase domain 1 (Pfam PF00270), helicase domain 2 (PF00271) and the RIG-I C-terminal regulatory domain (PF11648) (Fig. 1c). Eight species belong to the Elegans group and three — *C. becei, C. panamensis* and *C. waitukubuli* — to the Japonica group^18,20^. Every selection analysis used a fixed species topology pruned from a published phylogenomic tree built from 1,988 single-copy genes^18^, rather than a tree inferred from DRH-1 itself, so that the evolutionary framework is independent of the gene being tested.

### Three alignment methods agree, and the panel is synonymously saturated

Alignment is the step most likely to manufacture false signals of selection^12,13^, so we aligned the proteins with three methods that work on different principles: MAFFT L-INS-i^21^; PRANK, which places insertions and deletions with reference to a phylogeny^22^; and BABAPPAlign, which scores residue pairs with a learned, embedding-based residue-level function^23–25^. The untrimmed alignments were 1,224–1,237 columns long with 14–15% gap cells and agreed closely, with residue-pair F1 scores of 0.974–0.984 between methods. Gaps were concentrated in the N-terminal region, while the two helicase domains were almost gap-free (1–2.5% gap cells). Each alignment was also trimmed with the trimAl gappyout rule^26^, and every protein alignment was converted into a codon alignment by back-translation.

Two features of the divergence structure matter for everything that follows. Pairwise synonymous divergence, estimated with the yn00 method^27,28^, ranged from 0.21 to 4.94 substitutions per synonymous site across the 55 species pairs (median *d* _S_ = 2.28), with 53 pairs above *d* _S_ = 1. The two species descending from the lineage examined below differ by *d* _S_ = 2.15. Saturation at this level lowers the power of branch-level tests and makes their rate estimates imprecise^14^. It also reduces the information available to tell one substitution within a codon from several, which becomes central to the interpretation. Across all species pairs the median *d* _N_/*d* _S_ was 0.11, consistent with strong overall purifying selection on DRH-1.

### A strong signal of episodic diversifying selection on one lineage

Gene-wide testing detected episodic diversifying selection in the primary alignment (BUSTED^29^, *p* = 0.012) and in all eight formulations (*p* = 0.002–0.016). The result was therefore not specific to one alignment algorithm, one trimming decision or the inclusion of the most divergent sequence.

Branch-wise testing localised it to a single lineage: the ancestor of *C. panamensis* and *C. waitukubuli* (aBSREL^30^, Holm-corrected *p* = 1.9 *×* 10^*−*5^ in the primary analysis, *p ≤* 5.8 *×* 10^*−*5^ in every formulation, and significant after removal of *C. inopinata*). No other branch was significant in every formulation. We refer to this below as the focal lineage (Fig. 1a).

Branch tests detect elevated rate ratios, which can arise either because selection has intensified or because constraint has relaxed. We therefore tested selection intensity directly. The focal lineage showed strong intensification relative to the rest of the tree (RELAX^31^, *K* = 9.3, *p* = 2.2*×*10^*−*9^), and *K* exceeded 1 with *p <* 0.05 in all six formulations tested (*K* = 7.0–10.9; Supplementary Table S1).

To test whether the branch result depended on one implementation, we repeated it with an independent program built on a different statistical framework. The codeml branch-site test (PAML) placed the same lineage under positive selection far more decisively than aBSREL had: the likelihood-ratio test against the fixed-*ω* null gave LRT = 53.21 on one degree of freedom (*p* = 3.0 *×* 10^*−*13^), assigning 4.7% of sites on the foreground lineage to classes with *ω* at the program’s upper bound of 999 (Table 1). A one-ratio fit on the same data gave a global *ω* of 0.117, confirming strong average purifying selection across the gene. Bayes empirical Bayes analysis under the alternative model nominated six codons with posterior probability above 0.95, at alignment columns 350 (0.998), 936 (0.972), 615 (0.970), 931 (0.969), 531 (0.965) and 909 (0.962).

**Table 1.** Branch-site test (codeml Model A) with the focal lineage as foreground.

| Site class | 0 | 1 | 2a | 2b |
|---|---|---|---|---|
| Proportion of sites | 0.771 | 0.182 | 0.038 | 0.009 |
| Background *ω* | 0.090 | 1.000 | 0.090 | 1.000 |
| Foreground *ω* | 0.090 | 1.000 | 999 | 999 |

log *L* alternative −25231.98, null −25258.59; LRT = 53.21, df = 1, *p* = 3.0 × 10<sup>−13</sup>. Foreground *ω* is reported at the program’s upper bound and is not an estimate.

Only site-level testing failed to add support. MEME^32^ nominated 12 codons at uncorrected *p <* 0.05, but none met a false-discovery-rate criterion (lowest *q* = 0.79), so the evidence was consistent at the gene and branch levels without resolving to individual positions.

By the standards usually applied in this literature, this is a well-supported result.

### The signal survives alignment, taxon and recombination controls

Three classes of artefact could produce a result this consistent without any selection having occurred, and we addressed each.

Alignment error is the first. The signal was recovered under three alignment algorithms that share no scoring principle, in both trimmed and untrimmed form, so a method-specific error cannot explain it. We also added a dedicated rate class designed to absorb misaligned codons to the gene-wide model; it did not improve the fit (ΔAICc = +3.48; Table 2), indicating there is no substantial pool of alignment error for such a class to absorb.

**Table 2.**
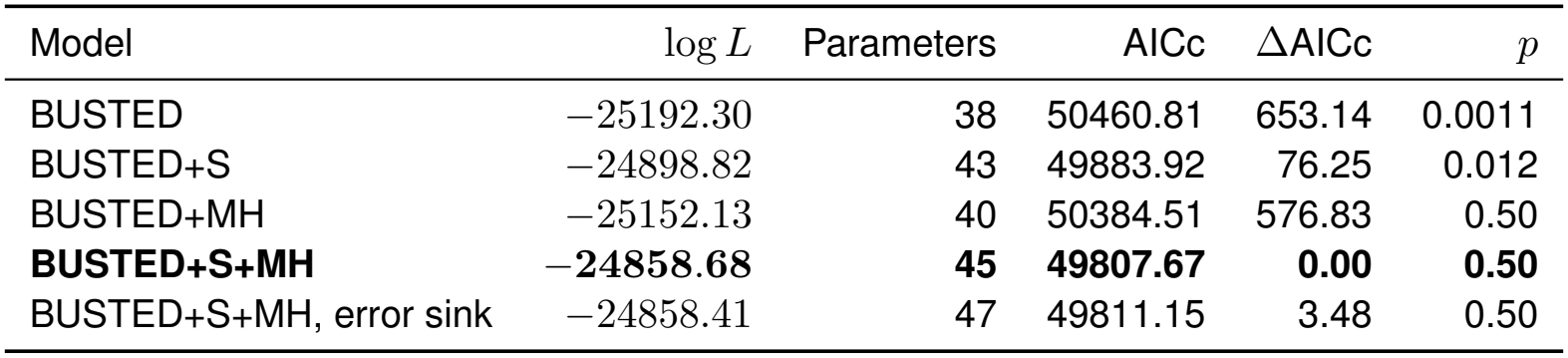
Gene-wide model comparison on the primary alignment. SRV, synonymous rate variation among sites; MH, multinucleotide substitutions.

Taxon sampling is the second. Removing *C. inopinata*, the most divergent sequence in the panel, left the branch result significant and left *K* elevated and significant.

Recombination is the third, because a gene with a mosaic history violates the single-tree assumption that every one of these tests makes. A genetic-algorithm screen (GARD)^33^ recovered one breakpoint in each untrimmed alignment, but the two alignments placed it at opposite ends of the gene — nucleotide 471 under MAFFT and nucleotide 3636 under BABAPPAlign — and in each case the minor partition was a short terminal block (157 and 12 codons; the latter only marginally above the 19-site minimum partition size). Support for partition-specific over shared topologies differed by more than two orders of magnitude between the two alignments (ΔAICc = 1220.4 and 4.8 at matched parameter counts). A breakpoint that does not reproduce between alignment methods and falls at an alignment terminus is more readily attributed to alignment uncertainty at sequence ends than to recombination within the coding region. Excising the MAFFT 5’ block and refitting the branch test to the remaining 1,067 codons strengthened the result rather than weakening it (Holm-corrected *p* = 1.3 *×* 10^*−*7^, *ω* = 181 on 3.5% of sites, against *p* = 1.9 *×* 10^*−*5^ on the full alignment), while the excised block produced no signal on any branch and an unbounded rate-ratio estimate, consistent with its lack of phylogenetic information (Supplementary Tables S4, S5).

None of the three standard artefacts accounts for the signal.

### The signal rests on codons that change at more than one nucleotide

A result that survives this much perturbation of the data invites a different question: what, mechanically, is producing it? Every analysis above shares two modelling assumptions. The first, that synonymous rates vary among sites, was included in the gene-wide test from the outset. The second, that a codon changes at only one nucleotide at a time, was not examined. We therefore refitted the gene-wide test under four models: without either feature, with each alone, and with both (Table 2; Fig. 2a).

**Figure 2.**
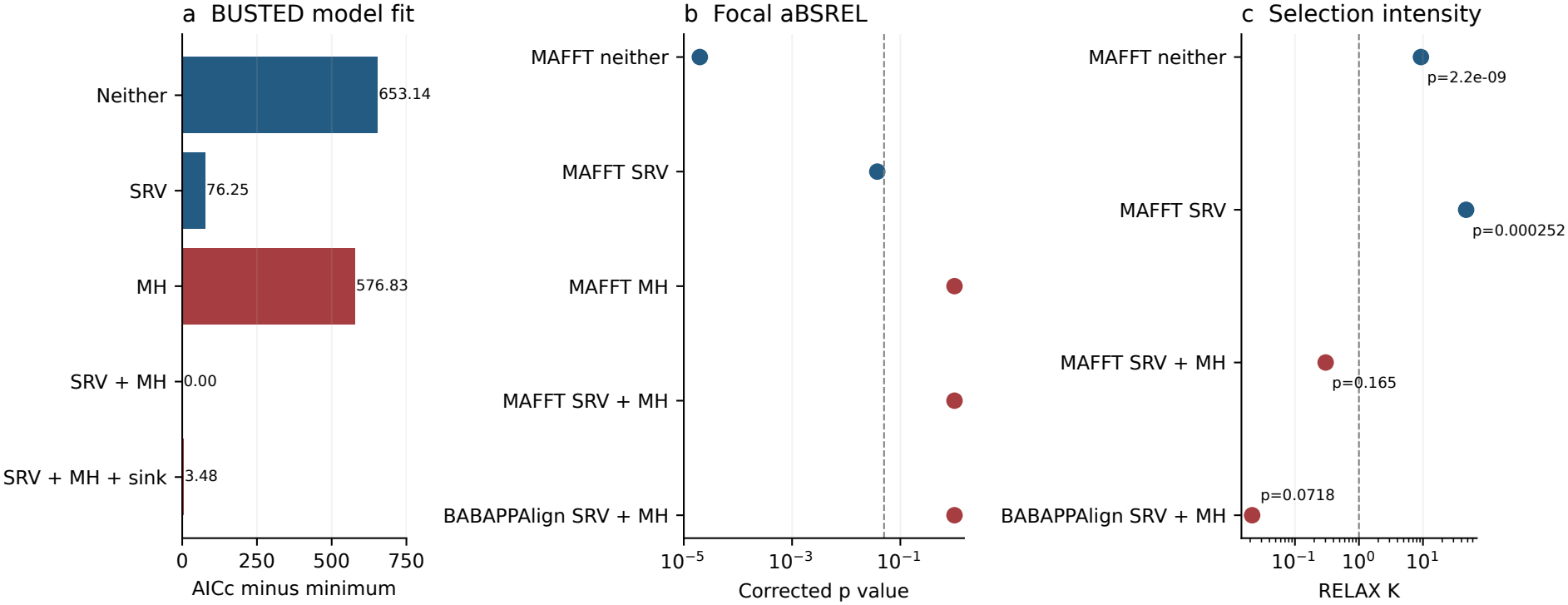
The lineage signal and the one modelling assumption that removes it. **(a.)** AICc difference from the best-fitting model in the gene-wide test on the primary alignment. Models that allow multinucleotide substitution are shown in red. The data prefer BUSTED+S+MH by 76 AICc units over the next model, and the error-sink class adds nothing. (**b**) Holm-corrected *p* value for the focal lineage under each completed configuration. The result is significant whenever multinucleotide substitution is excluded and is removed whenever it is allowed, on both alignments. (**c**) The selection-intensity parameter *K* for the focal lineage against all other branches, with nominal *p* values. Values above 1 indicate intensified selection. Nonsignificant estimates below 1 do not establish relaxation. SRV, synonymous rate variation; MH, multinucleotide substitutions.

The data strongly prefer the model that allows multinucleotide substitution, by 76 AICc units over the next-best model. Under that model the gene-wide test is not significant, and the same is true of the multinucleotide model without synonymous rate variation. The same ordering was obtained on the BABAPPAlign alignment (*p* = 4.2 *×* 10^*−*7^, 0.0037 and 0.50 for the baseline, +S and +MH models; Supplementary Table S2).

Refitting the branch test under the same models gave the same outcome (Table 3; Fig. 2b). With multinucleotide substitution in the model, no branch in the tree is significant, and the focal lineage is fitted with a single rate class at *ω* = 0.074 — a value indicating purifying selection. This holds on an independently constructed alignment and on the recombination-free partition of the primary alignment. The direct test of selection intensity behaves the same way: *K* = 0.30, *p* = 0.17 under the preferred model (BABAPPAlign *K* = 0.02, *p* = 0.072; Fig. 2c).

**Table 3.** The focal lineage under each model, with Holm correction across the 19 branches tested.

| Alignment | SRV / MH | Corrected *p* | *ω*, highest class | Rate classes | Branches sig. |
|---|---|---|---|---|---|
| MAFFT | no / no | 1.9 × 10<sup>−5</sup> | very large | 2 | 1 |
| MAFFT | yes / no | 0.038 | very large | 2 | 1 |
| MAFFT | no / yes | 1.00 | 0.40 | 2 | 0 |
| MAFFT | yes / yes | 1.00 | 0.074 | 1 | 0 |
| MAFFT, partition 2 | yes / yes | 1.00 | 0.072 | 1 | 0 |
| BABAPPAlign | yes / yes | 1.00 | 0.076 | 1 | 0 |

One test still returns a nominally significant value under the preferred model, and we report it for completeness: a gene-wide test restricted to the focal lineage as a designated test set gives *p* = 0.0097. That value is uncorrected, and the lineage was identified by the earlier scan of 19 branches; correcting for that search gives approximately 0.18. It is therefore consistent with the branch-level result rather than in tension with it.

We also note that the rate ratios estimated for the focal lineage under models without multinucleotide substitution are very large and come with very small site proportions. On a branch of length 0.06 separating descendants that differ by *d* _S_ = 2.15, such estimates are not identifiable, and we treat them as indicating the direction of the fit rather than as quantities.

### The operative assumption is multinucleotide substitution, not synonymous rate variation

Because the two model features were introduced together, we separated them (Fig. 2). Synonymous rate variation alone does not overturn the result: the gene-wide test remains significant (*p* = 0.012), the intensity test remains highly significant (*K* = 47.3, *p* = 2.5 *×* 10^*−*4^), and the branch test remains significant although substantially weakened (*p* = 0.038 against 1.9 *×* 10^*−*5^). Multinucleotide substitution alone removes significance from the gene-wide test (*p* = 0.50) and from the branch test (*p* = 1.00). Every test under every combination of the two features is collected in Supplementary Table S3.

The operative assumption is therefore multinucleotide substitution specifically, and not synonymous rate variation, which the original gene-wide analysis already accommodated. This matters for how the finding generalises. It also marks a limit on what the independent replication achieved: codeml, which produced the most significant result reported here, offers no option to model multiple hits at all, so its agreement with aBSREL confirms that the two programs read the same pattern in the data, not that the pattern has been correctly attributed.

### Why the two explanations cannot be separated here

Positive selection and multinucleotide mutation predict the same observable: codons in which two or three nucleotides differ between ancestor and descendant. A model that forbids simultaneous change must explain such a codon as several independent non-synonymous substitutions, which inflates the inferred rate ratio. A model that permits it explains the same codon as one mutational event. At low divergence the two are distinguishable because multiple hits are rare. In this panel they are not rare. Of the 466 codon columns at which a focal descendant differs non-synonymously from the panel consensus codon, 287 (62%) differ at more than one nucleotide position; counted as individual differences rather than as columns, the figure is 586 of 809 (72%) (Supplementary Table S6). At this divergence the single-substitution assumption is not occasionally violated but routinely so.

The codons the branch-site analysis identifies most confidently are drawn from this majority. Five of the six columns nominated at posterior probability above 0.95, including the H370 column, differ at more than one nucleotide; across the fourteen nominated above 0.90 the figure is eleven. These numbers are too small to support a claim of enrichment, and we do not make one. They establish the weaker and sufficient point that the sites carrying the branch-site signal are not a multi-hit-free subset of the gene that could be analysed separately.

### One high-confidence ancestral substitution on the focal lineage

Ancestral reconstruction does not depend on any selection test, so we used it to ask which amino-acid changes occurred on the focal lineage regardless of how the selection question resolves. Ancestral protein sequences were reconstructed on the fixed species topology by empirical Bayes marginal reconstruction under twelve combinations of substitution model, alignment and taxon sampling, including two profile-mixture models that allow site-specific equilibrium frequencies^34^.

Fifty-three positions differ between the parental and descendant reconstructions. One meets the most stringent criterion we defined: histidine to leucine at the position equivalent to *C. elegans* H370, in the first helicase domain. The direction is invariant across all twelve reconstructions. Posterior support at the descendant node is 0.950–0.966 throughout; support at the parental node is 0.952–0.963 under site-homogeneous models and 0.915–0.919 under profile-mixture models (Fig. 3a; Supplementary Table S7), so the change satisfies our Tier 1 criterion under the former and our Tier 2 criterion under the latter. The remaining 52 differences carry lower or less consistent support and are not interpreted individually.

**Figure 3.**
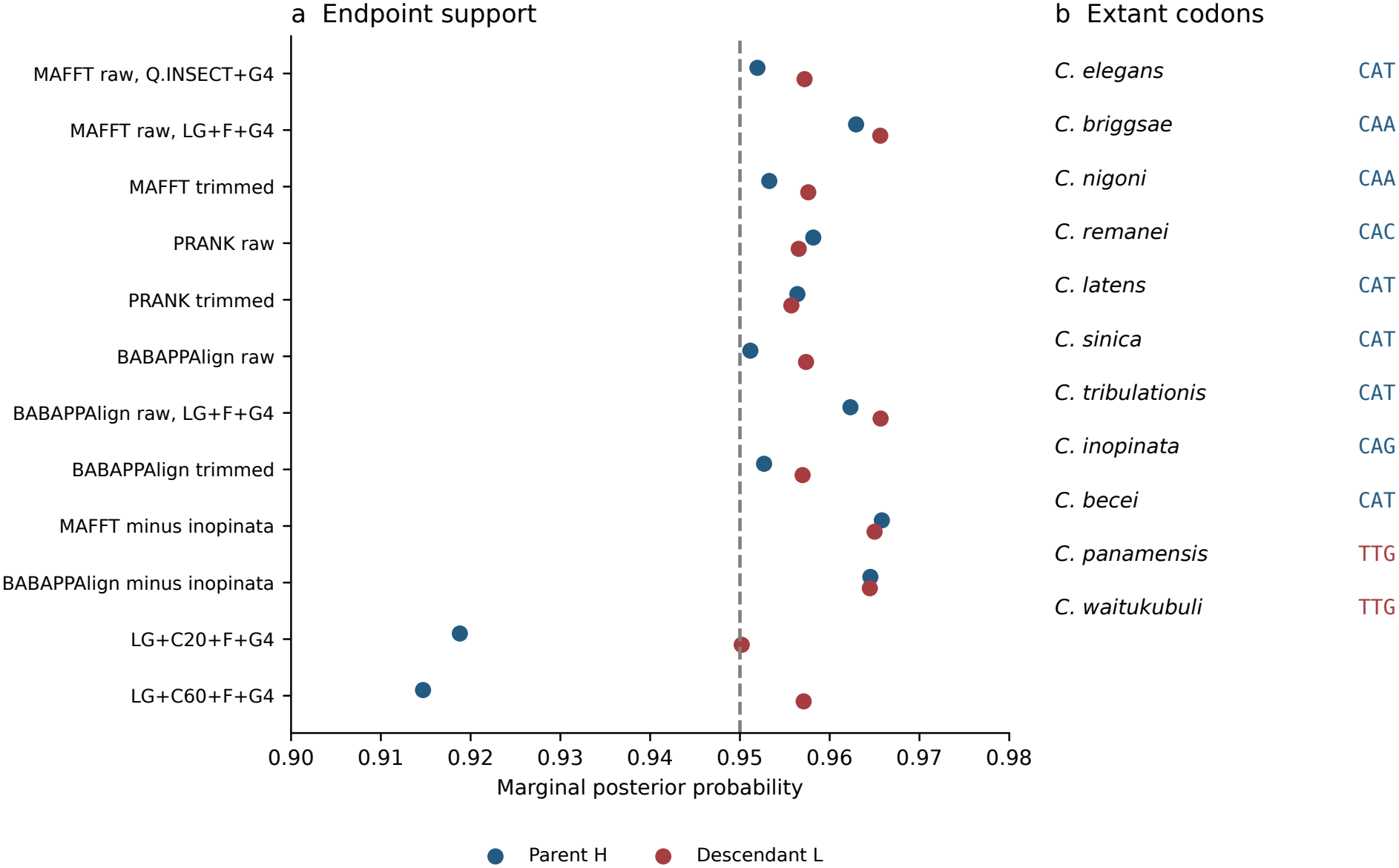
The reconstructed substitution and the codon that carries it. **(a.)** Marginal posterior probability of the maximum *a posteriori* state at the parental node (histidine) and the descendant node (leucine) across twelve reconstructions spanning alignment, trimming, taxon deletion and substitution model. The direction of the change is invariant; parental support falls below the Tier 1 threshold of 0.95 only under the two profile-mixture models. These are separate marginal posteriors, not a joint probability for one historical event. (**b**) The codon at the corresponding alignment column in all 11 species. Both descendants of the focal lineage carry TTG against a CAT histidine codon elsewhere; all three nucleotide positions differ, so a model forbidding simultaneous change must explain the substitution as three independent events.

Two analyses converge on this residue. Although MEME did not nominate it, the codeml branch-site analysis did: alignment column 531, corresponding to *C. elegans* residue 370, carried a Bayes empirical Bayes posterior of 0.965 under the alternative model.

The codon itself illustrates the central result of this study in a single observation. The histidine codon is CAT in *C. elegans* and in four of the five other histidine-coding species; both descendants of the focal lineage carry TTG (Fig. 3b). All three nucleotide positions differ. A model forbidding simultaneous change must account for this codon as three independent non-synonymous substitutions on a branch of length 0.06, which is what drives the foreground rate ratio to its bound and earns the site a high posterior; a model permitting multiple hits accounts for the same observation as one mutational event. We therefore treat H370L as the clearest reconstructed change on a lineage of interest, not as a selected site.

### H370 lies on an exposed surface, away from the RNA and every described interface

We mapped H370 onto chain A of the 2.9-Å cryo-EM structure of *C. elegans* DRH-1 bound to dsRNA^11,35^. The residue is fully resolved in the first helicase domain, immediately before a short *β*-strand. Its solvent-accessible area is 109.5 Å^2^, a relative exposure of 0.49 against a histidine reference maximum of 224 Å^2^; its side-chain nitrogens have no hydrogen-bond partner within 3.6 Å, and it lies 17.4 Å from the bound RNA, 18.9 Å from ADP and 19.2 Å from Mg^2+^ (Fig. 4a,b). It makes no contact with the bound nucleotide, cofactor or RNA in this conformation.

**Figure 4.**
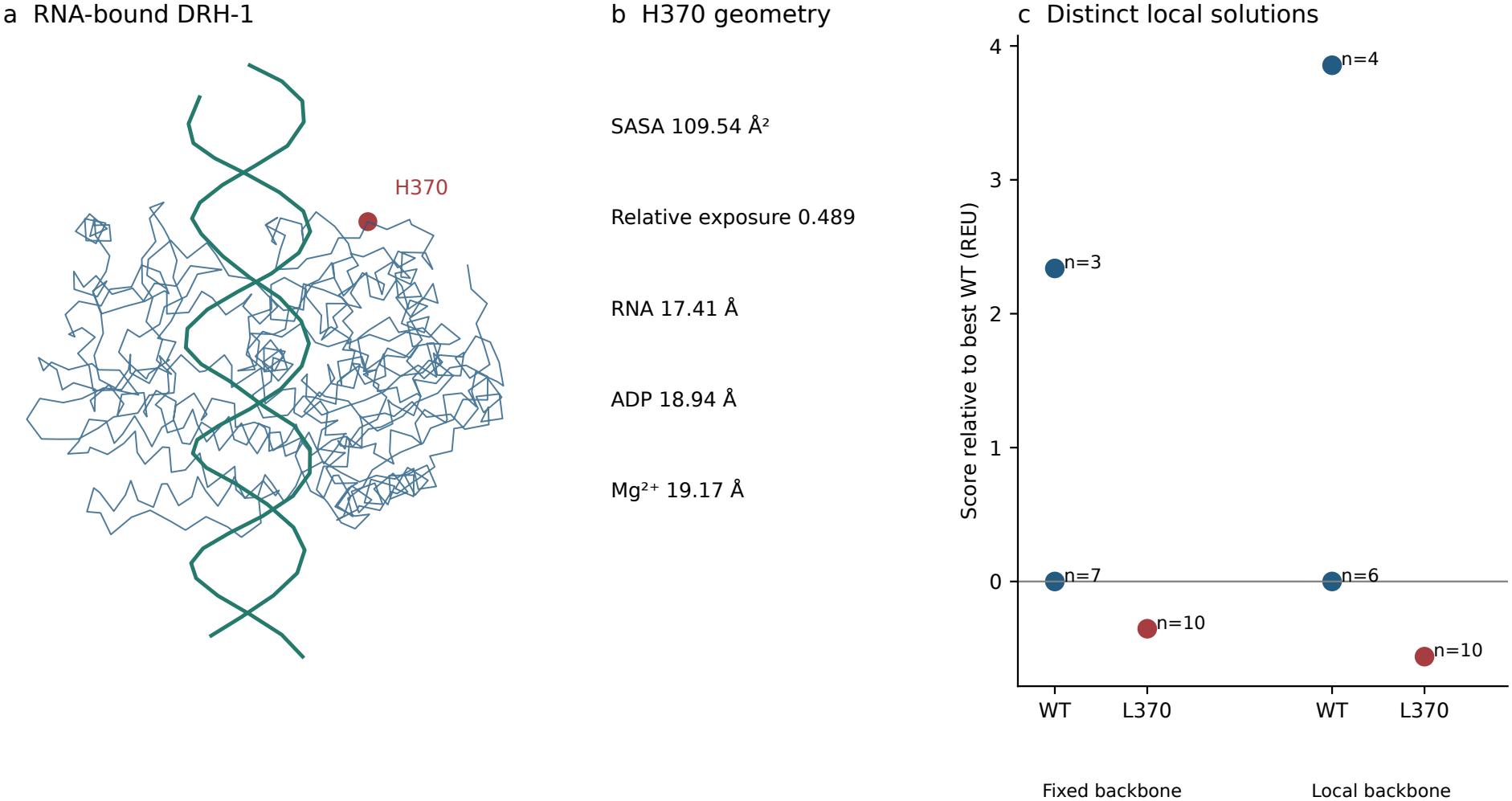
H370 lies on an exposed surface, remote from the RNA and the bound nucleotide. **(a.)** Chain A of the RNA-bound *C. elegans* DRH-1 structure (PDB 8T5S), with H370 marked. (**b**) Solvent exposure of H370 and its minimum heavy-atom distances to the bound RNA, ADP and Mg^2+^, computed in the deposited conformation. (**c**) Distinct local Rosetta energy solutions for wild type and H370L under a fixed-backbone and a local-backbone protocol; labels give the number of seeds converging on each solution. Scores are in Rosetta energy units and are not thermodynamic measurements.

Exposed surface positions are common sites of protein–protein contact, and DRH-1 functions in a complex in which the helicases of two DRH-1 molecules stack with that of DCR-1^36^. Because H370 lies in the domain that forms the DRH-1–DRH-1 contact, and because a residue named at that contact is only nine positions away in sequence, we measured the distance from H370 to every residue named at the described interfaces. The nearest is 16.9 Å; the remainder lie between 28 and 45 Å (Supplementary Table S8). None is a contact distance. H370 therefore does not participate in any interface described for the complex, although complete coordinates for those structures were not available and the comparison is to named residues rather than to a buried-surface calculation.

Paired Rosetta calculations indicate that leucine is accommodated at the position (Fig. 4c). Under a fixed-backbone protocol all ten paired differences favoured leucine, as did all ten under a protocol permitting local backbone movement; comparing the best wild-type solution with the mutant gives *−*0.35 and *−*0.56 Rosetta energy units respectively. A whole-protein relaxation protocol moved the models several ångströms from the experimental structure and produced dispersed differences of both signs, and was used only as a diagnostic. These are scoring-function values, not thermodynamic measurements, and the magnitudes are within the uncertainty of such calculations^37^. They indicate that the leucine side chain is compatible with the observed fold; they do not establish that the substitution is stabilising, neutral or without functional consequence. The calculation also used the modern *C. elegans* protein, and three of the seven residues packing against H370 differ from their reconstructed ancestral states, so the historical context differed from the one modelled.

## Discussion

DRH-1 carries a signal of lineage-specific diversifying selection that is as consistent as such signals get. It appears at the gene and branch levels in all eight formulations, is recovered by two independent implementations built on different statistical frameworks — one of which returns *p* = 3.0 *×* 10^*−*13^ — is corroborated by a direct test of selection intensity in all six formulations tested, and survives every control we applied. Under the procedures these tests are usually applied with, this would be reported as a positive result, and it would be a defensible one.

It is nonetheless not supported once codons are allowed to change at more than one nucleotide at a time. The reason is a specific non-identifiability rather than a flaw in the data or the analysis. Positive selection and multinucleotide mutation predict the same observable, and the two become separable only when multiple hits are rare enough to be informative. In this panel 72% of the non-synonymous differences between the focal lineage’s descendants and the rest of the panel involve more than one nucleotide, and five of the six codons that the branch-site test nominates above posterior probability 0.95 are among them. The data prefer the mutational explanation by 76 AICc units, and the single best-supported substitution on the focal lineage, H370L, is a change of all three nucleotides in one codon — the exact configuration about which the two hypotheses disagree.

This does not show that DRH-1 escaped diversifying selection in this lineage, and we do not claim it. It shows that comparative data at this divergence cannot establish it either way. The distinction matters for how such results should be reported: this is an absence of evidence under the better-fitting model, not evidence of absence.

Three features of the analysis bear on how generally this applies. First, the effect is specific to multinucleotide substitution. Modelling synonymous rate variation alone, which is already widely recommended^15^, leaves the gene-wide and intensity tests significant, so a laboratory that has adopted that recommendation is not thereby protected. Second, it is not alignment error or recombination: an explicit error-absorbing rate class does not improve the fit, the result is reproduced on an independently constructed alignment, and excising the only partition a recombination screen identifies strengthens rather than weakens it. Third, the issue is not confined to one program or one default setting. The default settings of HyPhy’s branch-level tests include neither feature, and codeml provides no way to model multiple hits at all. An analysis following the usual workflow in either program will not surface this. Reporting the model settings used, and the result under a model including both features, costs one additional run and would make such results interpretable.

The comparison with other antiviral genes is instructive, because the signature we recovered does not match the one this literature has established. Where positive selection in an antiviral protein has been confirmed functionally, it is characteristically recurrent, localised to individual sites, and concentrated on the surface that meets the pathogen. In primate protein kinase R the positively selected residues cluster at the interface bound by the poxvirus pseudosubstrate K3L, and swapping them switches sensitivity to the antagonist^38^. In TRIM5*α* the signal concentrates in a short variable patch of the B30.2 domain that determines which retroviruses are restricted^39^; in MxA it falls almost entirely in loop L4, the surface that sets antiviral specificity^40^. The vertebrate RIG-I-like receptors follow the same pattern, carrying site-level signals across mammals in their regulatory and RNA-recognition regions^41^. In the invertebrate case closest to ours, the antiviral RNAi genes of *Drosophila* are among the fastest-evolving in the genome, with selection resolvable at individual sites in *Ago2, Dcr-2* and *r2d2*^2,42^.

DRH-1 matches none of these features. The signal is episodic on a single lineage rather than recurrent across the phylogeny; no codon survives correction at the site level; and the one substitution that ancestral reconstruction resolves with confidence lies in helicase domain 1 rather than in the C-terminal regulatory domain where RLR selection concentrates, on an exposed surface 17 Å from the bound RNA and more than 16 Å from every residue named at an interface of the antiviral complex. Were DRH-1 engaged in an arms race of the kind documented for PKR, TRIM5*α* or MxA, the signature should fall on the surfaces that meet the virus. It does not.

Two readings of this are available and our data do not separate them. The first is that the apparent signal is a modelling artefact throughout, which the model comparison supports directly. The second is that antiviral RNAi in *Caenorhabditis* operates under a different selective regime from interferon-based immunity. DRH-1 recognises duplex RNA structure rather than a specific viral protein epitope, and no viral antagonist of DRH-1 has been described; the natural variation reported at the locus is a loss-of-function deletion polymorphism that abolishes antiviral competence in some wild isolates^8^, which fits fluctuating or relaxed constraint better than sustained diversification. A sensor whose ligand is a structural feature shared by many viruses has less to gain from residue-level change than one locked onto a particular protein.

The ancestral reconstruction is unaffected by any of this, because it does not depend on a selection test. It resolves one change on the focal lineage with high and model-robust support: histidine to leucine at the H370-equivalent position. Structural mapping places it on an exposed surface of the first helicase domain, distant from the RNA, the nucleotide site and every interface described for the antiviral complex, and local energetic calculations indicate the leucine side chain is accommodated on the experimental fold. We offer this as a defined historical change suitable for direct experimental testing rather than as a result about selection. A static structure cannot report on dynamics, on transient contacts, or on interfaces not yet described, and the calculations do not address function. The informative experiments would introduce leucine at this position, ideally together with the ancestral states at the three neighbouring positions that also differ, and measure ATP hydrolysis, dsRNA binding, assembly with DCR-1 and RDE-4, cleavage activity and antiviral competence; the reciprocal substitution in *C. panamensis* or *C. waitukubuli* would test the derived state in its own background.

The study has further limitations. Additional Japonica-group species would both sharpen the timing of the reconstructed change and, by breaking up long branches, reduce the saturation that makes the two explanations indistinguishable here. That is the most direct route to resolving the question this study leaves open. The species topology is well supported, but individual genes can have histories that differ from it. And no part of this study measures function.

The wider significance is methodological, and it bears on how the evolution of immune genes is read. Immune genes are the class in which positive selection is most often sought and most readily believed, and that expectation is itself a hazard: a strong signal in a gene of this kind invites confirmation rather than scrutiny. The result reported here would have passed every check ordinarily applied — three aligners, two trimming treatments, a taxon deletion, two independent implementations, a species topology estimated independently of the gene, and a recombination screen — and it would have been unsupportable, for a reason none of those checks can reach. Deep divergence is what makes a taxon group attractive for detecting episodic selection, and it is also what makes the adaptive and mutational explanations converge on the same data. For invertebrate immune genes, where panels are often assembled across tens of millions of years because closer relatives are unavailable, this is not an edge case. We suggest two things follow. Claims of episodic selection in such genes should be reported alongside the fit under a model permitting multiple hits, which costs one additional run. And functional localisation — whether the implicated residues sit on a surface that could plausibly meet a pathogen — deserves to be treated as part of the evidence rather than as interpretation added afterwards. On that standard DRH-1 remains an open question, and H370L a specific and testable hypothesis about one ancient change on one lineage.

## Methods

### Species resources, orthology and sequence quality control

Sixteen *Caenorhabditis* species with genome assemblies, protein and coding sequence sets and orthology and paralogy tables in WormBase ParaSite release 19^19^ were audited before any sequence was analysed. Candidate DRH-family loci were collected by following the orthology links of the *C. elegans* DRH-1 and DRH-3 genes and then one paralogy link from every linked locus. Candidates were scanned with HMMER 3.4 against Pfam profiles PF00270, PF00271 and PF11648, aligned with MAFFT L-INS-i, trimmed with trimAl, and used to infer a maximum-likelihood tree in RAxML-NG under LG+F+Γ_4_ with 100 bootstrap replicates, rooted on the DRH-3 clade. A record was accepted only when database orthology, phylogenetic placement, complete and correctly ordered domain architecture and exact translation agreed, and when no second locus in the same species was equally well supported. Four species failed this standard. *C. brenneri* carries two closely related full-length DRH-1-like loci and nothing in the data justifies choosing between them; the only DRH-1 models in *C. tropicalis* and *C. sulstoni* are incomplete or split across fragments; and the *C. zanzibari* model, at 2,061 residues, contains two complete sets of the three diagnostic domains, as expected if two genes had been merged into one annotation. *C. japonica* was excluded at sequence quality control: its model encodes 837 residues, 19% fewer than the panel median, with the missing N-terminal region annotated as a separate gene on the opposite strand of a fragmented legacy assembly. A newer chromosome-level assembly (GCA_963572235.1) has no gene annotation, so we excluded the species rather than join the sequence by hand.

### Alignment, divergence and phylogenetic frame

Proteins were aligned with MAFFT 7.526 L-INS-i, PRANK v.170427 and BABAPPAlign 1.4.0, each untrimmed and trimmed with trimAl `-gappyout`, and threaded into codon alignments with integrity checks. Pairwise *d* _N_/*d* _S_ was estimated with yn00 in PAML. The analysis topology is the exact 11-species pruning of the published CAT-GTR+Γ species tree^18^; branch lengths were re-estimated from the DRH-1 data in every fit.

### Selection analyses and model comparison

All HyPhy tests used version 2.5.103^43^ with the universal genetic code. BUSTED was fitted in four configurations — without synonymous rate variation and without multiple-nucleotide substitutions, with each alone, and with both — using three *ω* classes and three synonymous rate classes where applicable, and compared by AICc; a further fit added the error-sink rate class. aBSREL was fitted in the same four configurations with Holm–Bonferroni correction across branches. RELAX was fitted with the focal lineage as the test set and all other branches as the reference, in three configurations. MEME tested every codon, with Benjamini–Hochberg correction within each formulation. As an independent check on the branch result we fitted the codeml branch-site test (PAML 4.10.10)^28,44^ with the focal lineage as foreground, comparing Model A with *ω*_2_ estimated against the same model with *ω*_2_ fixed at 1 by a likelihood-ratio test on one degree of freedom, with Bayes empirical Bayes posterior probabilities for individual codons^45^; a one-ratio fit provided the global rate ratio. codeml assumes a constant synonymous rate and provides no option for multiple-nucleotide substitutions. We note that the default settings of `absrel` and `relax` are `srv = No` and `multiple-hits = None`, whereas `busted` defaults to `srv = Yes`; the configuration used is stated for every result reported.

### Recombination screen and partition-wise retest

Recombination was screened with GARD^33^ in HyPhy 2.5.103 on each untrimmed nucleotide alignment, with site-to-site rate variation modelled by a four-class general discrete distribution (`--rv GDD --rate-classes 4`). The exhaustive single-breakpoint scan was used (`--max-breakpoints 1`); the unbounded genetic-algorithm step-up over additional breakpoints did not converge within the available computation, and the single-breakpoint scan is the component that evaluates whether a supported breakpoint reflects topological incongruence. GARD assesses this by refitting the same partitions under one shared topology and comparing c-AIC at matched parameter counts. To test whether the recovered breakpoint affected the selection inference, the MAFFT alignment was divided at the breakpoint on codon boundaries (codons 1–157 and 159–1225; codon 158 straddles the breakpoint and was excluded) and aBSREL refitted to each partition under both the default configuration and the +S+MH configuration.

### Ancestral sequence reconstruction

Ancestral amino-acid states were inferred in IQ-TREE 3.1.4 on the fixed topology by empirical Bayes marginal reconstruction^46^. ModelFinder selected Q.insect+Γ_4_ by BIC; LG+F+Γ_4_ provided a model sensitivity, and the reconstruction was repeated under the profile-mixture models LG+C20+F+Γ_4_ and LG+C60+F+Γ_4_^34^. Nodes were identified by their descendant sets rather than by label. Each difference was assigned to Tier 1 if both posterior probabilities were at least 0.95, the same change was recovered in every reconstruction and no alignment gap occurred within two columns; to Tier 2 if both posteriors were at least 0.90 and the change was recovered throughout; and to Tier 3 otherwise.

### Structural analysis and Rosetta calculations

Geometry was computed from chain A of PDB 8T5S^35^ with all heavy atoms and the bound RNA, ADP and Mg^2+^. Solvent-accessible surface area was calculated by the Shrake–Rupley method^47^ with a 1.4-Å probe and is reported relative to a histidine reference maximum of 224 Å^248^. Minimum heavy-atom distances were computed from H370 to each residue named at the DRH-1–DRH-1 and DRH-1–DCR-1 contacts of the cleavage-competent antiviral complex^36^; all twelve named residues match their stated amino-acid identity in 8T5S, confirming a common numbering scheme. Rosetta calculations used PyRosetta-4 and the ref2015 score function on chain A residues 290–999 without RNA or ligands, in a whole-protein FastRelax diagnostic protocol, a fixed-backbone protocol repacking H370 and the residues within 8 Å, and a protocol permitting Cartesian backbone movement at residues 368–372; ten paired replicates each. Differences are mutant minus wild type in Rosetta energy units and were not converted to kcal mol^-1^.

### Counting multinucleotide codon differences

For each codon column, the codon of each focal descendant was compared with the most frequent usable codon among the nine other species, and the number of differing nucleotide positions was recorded. Columns gapped in either focal descendant, columns with no usable outgroup codon, stop codons and synonymous differences were excluded. Two counting conventions are reported because they answer different questions and have different denominators: per column, where a column counts once and is scored multinucleotide only if every differing descendant differs at more than one position; and per difference, where each (descendant, column) pair counts separately. Both are given for the whole gene and for the codeml Bayes empirical Bayes site sets at three posterior thresholds in Supplementary Table S6. This is a measure of accumulated divergence between the focal species and the rest of the panel, not of change on the focal branch itself.

### Statistics and reproducibility

Selection tests used likelihood-ratio tests implemented in HyPhy, with Holm–Bonferroni correction across branches and Benjamini–Hochberg correction across codons. Paired Rosetta calculations are computational, not biological, replicates; we report means, medians, standard deviations, sign counts and the number of distinct converged solutions, and no inferential test. All figures and tables were generated by scripts that read the primary outputs of each program.

## Data availability

All sequences, alignments, trees, primary outputs of HyPhy, IQ-TREE, PAML and PyRosetta, the coordinate files used, and the derived tables underlying every figure are deposited in Zenodo at https://doi.org/10.5281/zenodo.24282986. Public resources used are WormBase ParaSite release 19, PDB entry 8T5S, AlphaFold DB entry AF-G5EDI8-F1, and the species tree of Stevens *et al*.^18^

## Code availability

All code needed to regenerate every figure, table and statistic from the primary outputs is included in the Zenodo archive under the MIT licence.

## Acknowledgements

We thank the open-source software and database communities whose tools, documentation and public resources made this study possible.

## Author contributions

N.G. conceived and designed the study, curated the data, performed the computational analyses and validation, prepared the figures, and wrote the original manuscript. D.S. supervised the study and contributed to manuscript writing and revision. A.D., Ar.G., S.B., S.D., K.G., A.R., S.G. and An.G. contributed to data curation and execution of the work. All authors read and approved the final manuscript.

## Use of generative artificial intelligence

Generative AI was used under human direction to assist with manuscript drafting, language revision and the organisation of existing computational results. No new biological data were generated by AI, and no figure was generated by AI; all figures were produced by scripts reading primary analysis outputs. The authors verified the analyses, numerical values, references and interpretations and are fully responsible for the work.

